# Comparison of Disease Following Infection with Historical (2007) and Contemporary (2026) Bundibugyo Virus Variants in Nonhuman Primates

**DOI:** 10.64898/2026.12.22.775581

**Authors:** Lindsay GA McKay, Bruno La Rosa, Nadia Storm, Thomas Westermann, Emily LaVerriere, Hilary Staples, Margaux Seyler-Schmidt, Laurindo T Fonesca, Destina G Vivo Amore, Tillie R Ripin, Marisa I Ih, Jacob T Purinton, Natalia J Armstrong, Ming Lo, Aoife O’Connell, Hans Gertje, Charles Lisboa, Jillian Petrosky, Sasha Behar, Nicholas Crossland, John H. Connor, Robert Davey

## Abstract

As the fastest growing recorded Ebola virus disease outbreak, the ongoing 2026 outbreak of Bundibugyo virus (BDBV) urgently requires accurate models of disease pathogenesis for the evaluation of medical countermeasures. The differences in sequence between the circulating BDBV isolated from the 2007, 2012 and 2026 outbreaks have already been documented. There is a significant gap in understanding how these differences may affect vaccine and therapeutic efficacy testing. To date, no published studies have been conducted using the 2026 variant of BDBV. As such, we sought to develop a well characterized NHP model using a 2026 BDBV virus. To this end, we conducted comparative studies in cynomolgus macaques of a 2007 BDBV variant and a molecular clone of the 2026 variant (rBDBV2026) representing the consensus sequence of the highest sequence depth isolate from early in the outbreak. These variants (BDBV2007 and rBDBV2026) differ by approximately 200 nucleotide substitutions spread across the virus genome, with changes in genes of known importance for pathogenesis (VP35, VP30, L). The comparative studies involved two cohorts of n=10 (n=20 in total) each challenged with a target dose of 10,000 PFU via IM administration, followed by a 35-day observation and bio-sampling period. Studies compared disease signs and clinical measurements and observed a notable difference in survival and the development of clinical symptoms between the two cohorts.

## Introduction

Bundibugyo virus (BDBV) (*Orthoebolavirus bundibugyoense*), a member of the family *Filoviridae*, is an enveloped, negative-sense single-stranded RNA virus that causes Ebola virus disease (EVD), a severe and often fatal hemorrhagic fever syndrome in humans and nonhuman primates (NHPs) [1-3]. Transmission occurs primarily through direct contact with infected blood, tissues, or other body fluids from infected humans or susceptible animal hosts [1,3]. Clinical disease is characterized initially by pyrexia, malaise, gastrointestinal dysfunction, and progressive systemic illness, which can culminate in vascular leakage, coagulopathy, multiorgan dysfunction, shock, and death [1-4]. Disease severity appears driven by uncontrolled viral replication and profound dysregulation of host immune responses [2,4,5]. Infection of monocytes, macrophages, dendritic cells, and endothelial cells contributes to a cascade of inflammatory mediators that promote endothelial dysfunction, loss of vascular barrier integrity, coagulation abnormalities, and widespread tissue injury [2,4-6]. These pathogenic processes collectively underpin the hallmark systemic inflammatory and hemorrhagic manifestations observed during severe filovirus infection [2,4,5].

Despite only three documented outbreaks since its discovery in Uganda in 2007, BDBV continues to pose a substantial health threat [7,8]. Historical outbreaks have demonstrated case-fatality rates ranging from approximately 30% to 55%, while the ongoing 2026 outbreak in the Democratic Republic of the Congo (DRC) has a reported fatality rate approaching 50% with over 13,000 confirmed cases, underscoring the public health concern [8-10]. The risk posed by BDBV is compounded by a lack of licensed vaccines or therapeutics specifically approved to treat BDBV infection [8-10]. Although significant advances have been achieved for Ebola virus, including licensed vaccines and monoclonal antibody-based therapeutics [11-14], these countermeasures do not provide assured cross-protection against heterologous orthoebolaviruses, leaving an unmet need to address future BDBV outbreaks.

Sporadic BDBV outbreaks presents substantial challenges for conventional clinical development [8,9]. Outbreaks are often geographically constrained, short-lived, and difficult to anticipate, limiting opportunities to conduct adequately powered efficacy trials in humans [15]. Consequently, development of BDBV medical countermeasures (MCMs) relies heavily on well-characterized animal models capable of recapitulating key features of human disease and predicting clinical benefit [15-20]. Presently, the animal model that gives strongest correlation to human disease involves cynomolgus or rhesus macaques [16,17,21,24] with mice not showing disease signs unless immunologically deficient or using a host adapted virus [27] with the exception of IFN-deficient mice [28] and ferrets providing many disease correlates but with a faster onset to symptoms and death [29]. Specifically, NHPs reproduce clinical, virological, pathological, and immunological manifestations observed in humans [16,17,21]. Accordingly, the further development of rigorously characterized NHP models of BDBV infection represents a necessary prerequisite for advancing vaccines, antibody therapeutics, and other candidate MCMs toward regulatory approval [15-17]. Recently, Fenton et al. [22] described in a pre-print the natural history and pathogenesis of BDBV disease in cynomolgus macaques following exposure to a historical BDBV isolate from the 2007 outbreak. Compared to other filoviruses, it demonstrated a protracted disease course (9-17 days post infection) characterized by systemic inflammation, coagulopathy, and a fatality rate consistent with human BDBV outbreaks. These findings further support the suitability of cynomolgus macaques as a relevant model for BDBV countermeasure development. However, the continued evolution of BDBV and the size of 2026 outbreak highlight the importance of understanding whether sequence variation seen between variants is responsible for differences in disease phenotype that could influence model performance and MCM evaluation.

In the present study, we compared a low-passage BDBV isolate originating from the 2007 Uganda outbreak (BDBV2007) and a recombinant molecular clone representing the consensus sequence of an early 2026 BDBV outbreak isolate (rBDBV2026). By directly comparing disease progression, virological kinetics, and pathological outcomes between these challenge stocks, we sought to determine whether outbreak-associated viral genetic variation influences virulence or disease course and to evaluate the suitability of both challenge agents for future Animal Rule-supported efficacy studies. Given the continued emergence and re-emergence of BDBV, the establishment of robust, translationally relevant, and contemporaneously representative animal models remains essential for accelerating MCM development and strengthening outbreak preparedness [8-10,15].

## Results

### Recombinant BDBV 2026 stock characterization

A significant bottleneck in the evaluation of outbreak variants has been the acquisition of infectious material. Isolation of an infectious virus from the 2007 outbreak involved culture of material from 29 patient samples with 4 yielding viable virus, a 13% success rate [7]. Sequence information from patient samples involving the outbreak virus was almost immediately available by the efforts of Drs Mbala-Kingebeni, Jean-Christophe and Membenyu-Tamfum from the DRC Instituit National pour la Recherche Biomedicale (INRB) through PathoPlexus (https://pathoplexus.org/). We constructed a recombinant form of the outbreak virus exactly representing the consensus sequence of an isolate (PP_006XHKB.1) containing the with greatest sequence depth (>2500x) and by June had obtained a viable isolate. The genome sequence represented the 7U form of the virus as this has previously been thought to be key for EBOV disease [30,31]. Nanopore sequencing showed significant agreement with the expected genome sequence (no fixed SNPs >2% in the population), with no consensus-level mutations other than a single substitution at nucleotide 18879.

Three single-nucleotide variants were also present above 2% frequency (see methods). Sequencing determined that the BDBV2007 stock was 96.4% 7U/3.6% 8U and rBDBV2026 was 94.9% 7U/5.1% 8U (Supplemental Figure 1C) indicating that limited sequence editing had occurred during culture passage of rBDBV2026. Analysis with DI-tector [32] showed no evidence of defective viral genomes (DVGs). A similar characterization of the Illumina sequencing data of the BDBV2007 stock obtained from BEI indicated similar levels of 7U (Supplemental figure 1) and that DVGs accounted for ∼2% of viral reads (Supplemental figure 2). This analysis indicated that each stock was similar in genomic sequence composition, primarily differing in the nucleotide polymorphisms that distinguish each variant (Figure 1B). Replication kinetics in Huh7 cells were similar between rBDBV2007 and rBDBV2026 (Figure 1C) with the exception of a minor difference at 4 days post infection.

**Figure 1:**
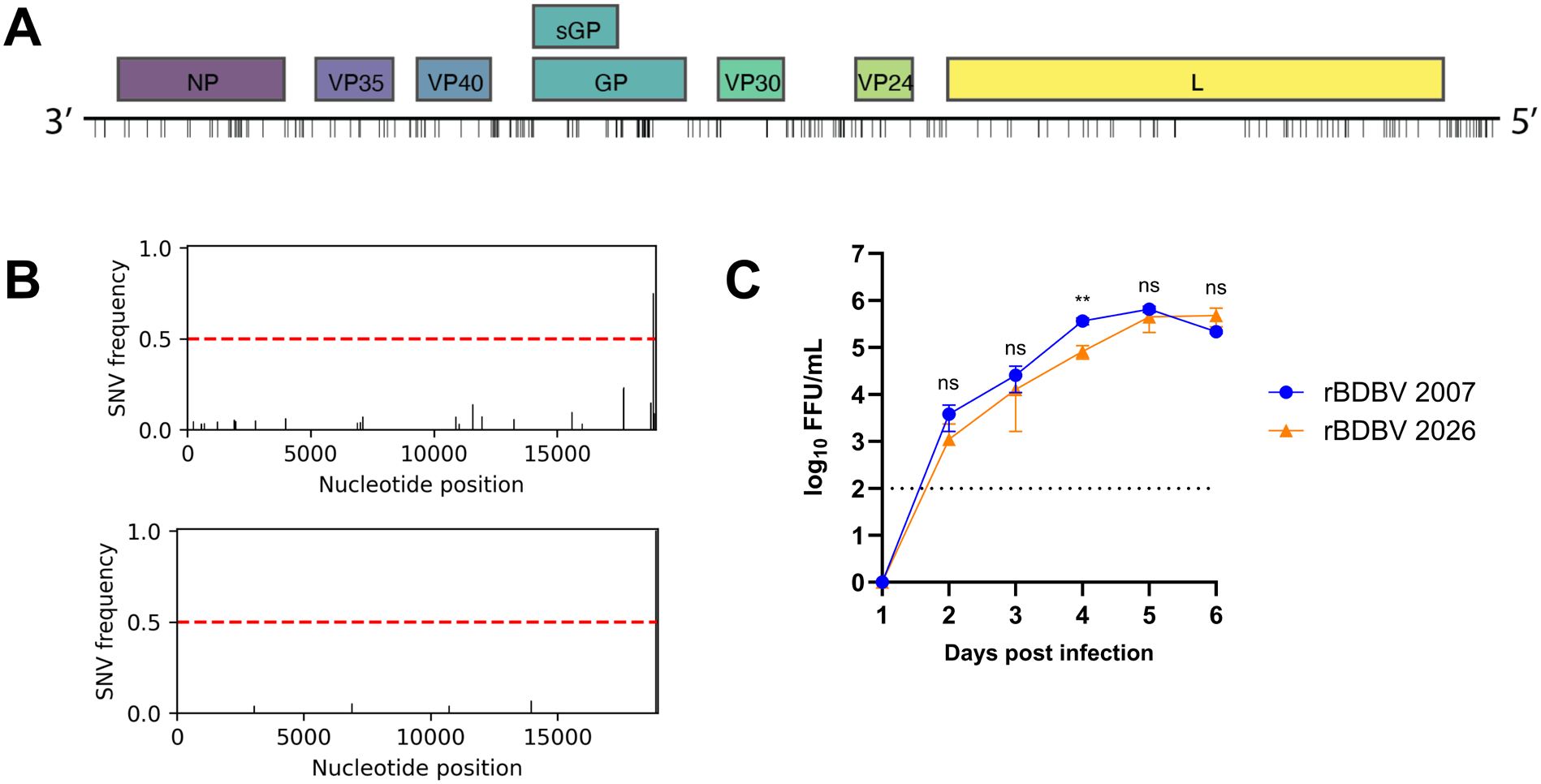
Characterization of a recombinant form of BDBV 2026. Figure 1A - Alignment of BDBV2007, BDBV2026 sequences. The schematic shows the BDBV genome with genes indicated by boxes. Vertical lines indicate nucleotide changes between r2007 and r2026 BDBV. Figure 1B - Single nucleotide variance (SNV) analysis of the BDBV2007 (top) and rBDBV2026 (bottom) isolates. Figure 1C - Growth kinetics of the rBDBV2007 and rBDBV2026 isolates. Huh7 cells were infected at MOI 0.01 with the indicated isolates, and supernatant was harvested daily until the appearance of complete CPE (6 dpi). Supernatant was titrated on Huh7 cells using a focus-forming assay and staining for viral antigen.

### Study Design

Two cohorts (n=10 each, 20 total) of Asian origin (Vietnam and Cambodia) cynomolgus macaques were challenged 10,000 PFU of BDBV via IM administration on study day 1. Actual challenge doses are provided in the Methods. The first cohort was challenged with BDBV2007 (BEI NR-48869), whilst the second cohort was challenged using a well characterized virus stock derived rBDBV2026. The two cohorts were not aged matched due to the limitations of animal availability. The mean age and weight of the animals enrolled in the 2007 cohort was 7.4 years and 6.24 kg (6F/4M), compared to 2.9 years and 2.51 kg in the 2026 cohort (5F/5M). Demographic information for both cohorts is available as Supplemental Table 1.

Animals were monitored for disease progression and euthanized when moribund and reaching pre-defined humane endpoint criteria or the end of the study (EOS) at 35 dpi. Blood was collected every 2-4 days up to day 14 and then every 7 days until day 35 (Figure 2).

**Figure 2:**
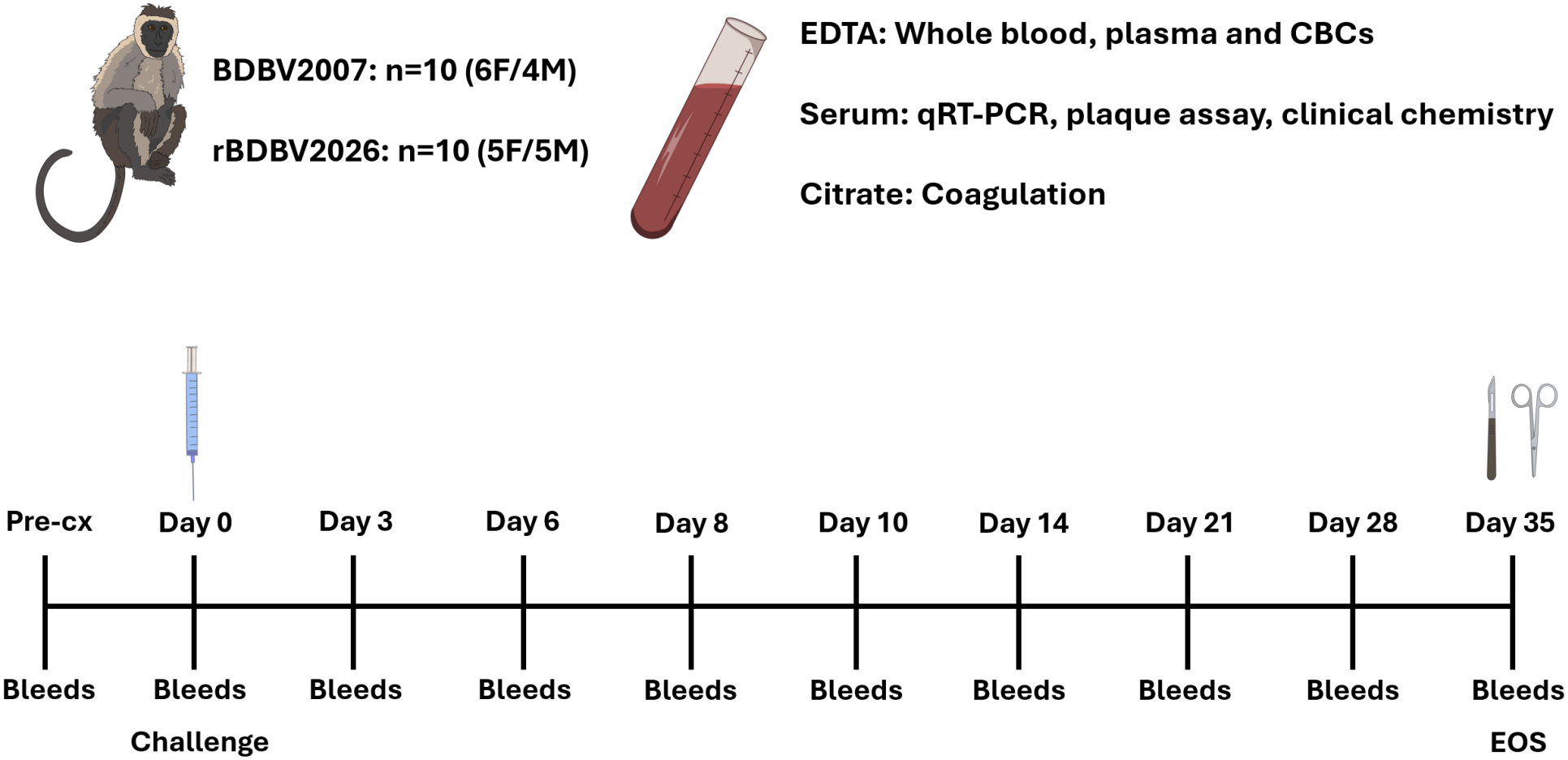
Timeline and blood collection timepoints for the BDBV2007 and rBDBV2026 cohorts. All timepoints were the same between cohorts with the exception of no collections on day 0 in the rBDBV2026 cohort.

### Survival and Clinical Observations

Survival/non-survival was designated as the primary outcome for each study. As shown in Figure 3A, 20% of animals (2/10) in the BDBV2007 cohort survived to the end of the study (blue line), compared with 50% (5/10) in the rBDBV2026 cohort (orange line). Consistent with previously published studies [21,22,23,24,25] in the BDBV2007 challenge cohort mortality began at 9 days post-infection (dpi) and continued through 19 dpi. In contrast, in the rBDBV2026 challenge cohort mortality was observed between 11 and 17 dpi demonstrating a 2-day delay succumbing to infection in the rBDBV2026 cohort relative to the BDBV2007 cohort.

**Figure 3:**
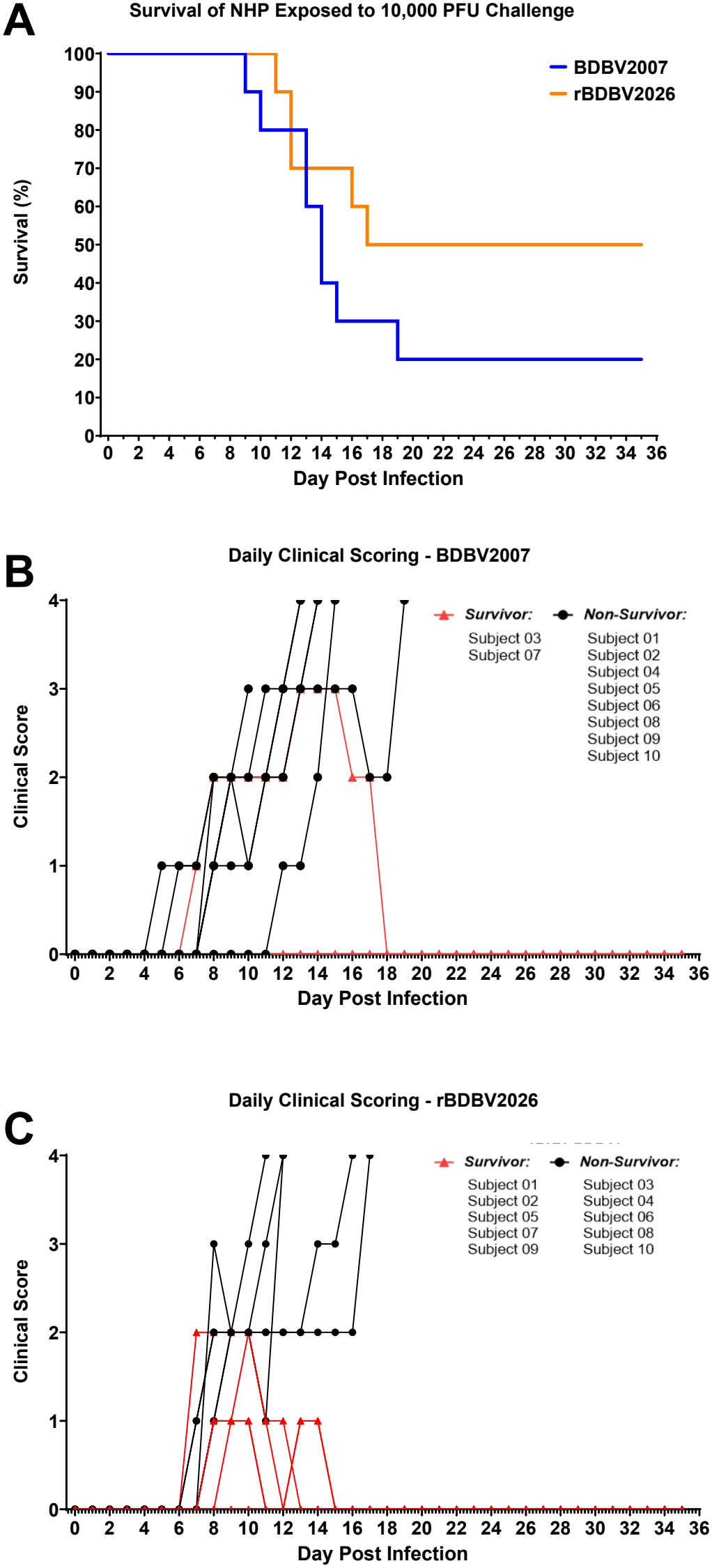
Comparison of survival and clinical observations. A - Kaplan-Meier Survival Curve of the BDBV2007 isolate challenge cohort (blue line) and rBDBV2026 challenge cohort (orange line). B and C - clinical scores of animals who received challenge with the BDBV2007 stock (B) or 2026 stock (C). Individual animal scores are shown with black lines representing non-surviving subjects, and red lines surviving subjects.

Figures 3B and 3C show the progression of clinical scores, with the highest clinical score recorded for each animal on each study day. Animals reaching a score of “4” were euthanized according to the criteria described in Supplementary Table 2. Figure 3B shows the systematic increase in clinical scores of animals in the BDBV2007 cohort starting on 5 dpi onwards. Of the two animals which survived until the end of the study, subject 03 had a consistent score of “0” whilst subject 07 reached a clinical score of “3” before recovering. In the rBDBV2026 cohort, clinical scoring initiated at 7 dpi (Figure 3C, consistent with the 2-day delay in onset to mortality. Of the five rBDBV2026 animals that survived to the end of the study, subject 01 consistently scored a “0”, while the remaining four surviving animals scored “1” or “2” on days 9 – 14 post infection.

### Comparative Clinical Pathology

Several clinical pathology parameters are impacted by filovirus infection, including infection with BDBV [22,24,25]. These altered parameters reflect multiple aspects of disease pathogenesis, including hepatic injury and inflammation (albumin - ALB, alanine aminotransferase - ALT, and aspartate aminotransferase - AST), inflammation and immune activation or a compromised immune response (lymphocytes - LYM and monocytes - MON), and alterations in coagulation, hematological status, and vascular integrity (hemoglobin - HGB, platelets - PLT, and activated partial thromboplastin time - aPTT). Here, We compared the longitudinal profiles of these clinical pathology parameters between the two challenge cohorts to characterize differences in disease-associated responses.

Figures 4A and 4B compare serum albumin (ALB) concentrations across the study duration. All animals, with the exception of one survivor in each cohort (BDBV2007 cohort, Subject 03; rBDBV2026 cohort, Subject 01; red lines), exhibited a decrease in ALB concentrations below baseline during the critical phase, with decreases evident as early as 3 dpi. Both of these surviving subjects consistently failed to meet euthanasia criteria (Figure 3B and C, above). In all non-surviving animals, ALB concentrations continued to decline through the period immediately prior to disease peak, consistent with liver-related pathology associated with EVD. Both surviving animals in the BDBV2007 cohort had a decrease in ALB before recovering prior to the end of study, similar to the 5 surviving animals in the rBDBV2026 cohort.

**Figure 4:**
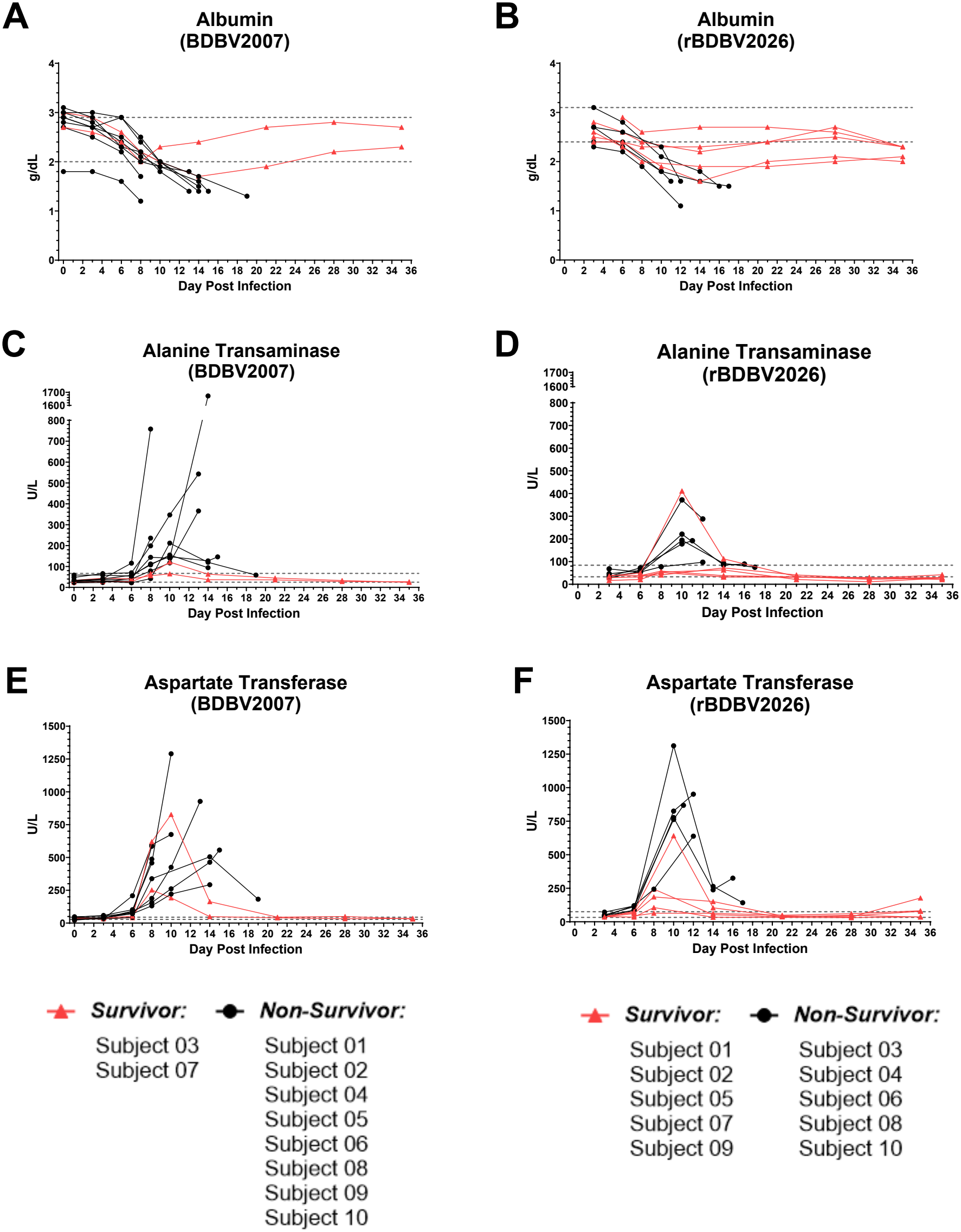
Comparison of liver-related clinical pathology markers between the BDBV2007 stock (A, C and E) and rBDBV2026 stock (B, D and F). A and B – ALB (g/dL), C and D – ALT (U/L), and Figure E and F – AST (U/L). Black lines represent non-surviving subjects, and red lines for the surviving subjects. Grey dotted lines indicate the upper and lower baseline values for each analyte generated from the combined pre-challenge values for each cohort.

More substantial differences in the ALT levels were observed between challenge cohorts (Figures 4C and 4D). Animals exposed to rBDBV2026 reached no higher than 411 U/L (subject 02, surviving subject), whilst 3 non-surviving subjects (Subjects 04, 05 and 10) exposed to BDBV2007 reached 543 – 1672 U/L just prior to death potentially indicating a greater hepatocellular injury in the BDBV2007 cohort. Interestingly, animals that survived to later time points before death (BDBV2007 cohort, Subject 06 – 19 dpi; rBDBV2026 cohort, Subject 10 – 16 dpi, and Subject 17 – 17 dpi) exhibited decreases in both ALT and AST concentrations toward baseline (Figures 4C/D and 4E/F).

All subjects in the rBDBV2026 cohort and 9/10 subjects (except subject 08) in the BDBV2007 cohort had a defined decrease in lymphocyte counts (LYM) at 6 dpi followed by the majority of all subjects demonstrating an increase in LYM consistent with an infection response (Figure 5A and 5B). Notably, Subject 02 in the rBDBV2026 cohort had a peak in both LYM and MON at 21 dpi, potentially indicating a continued state of infection. Notably, rBDBV2026 Subject 02 had a minor secondary peak in viremia on 28 dpi (Figure 7B, below).

**Figure 5:**
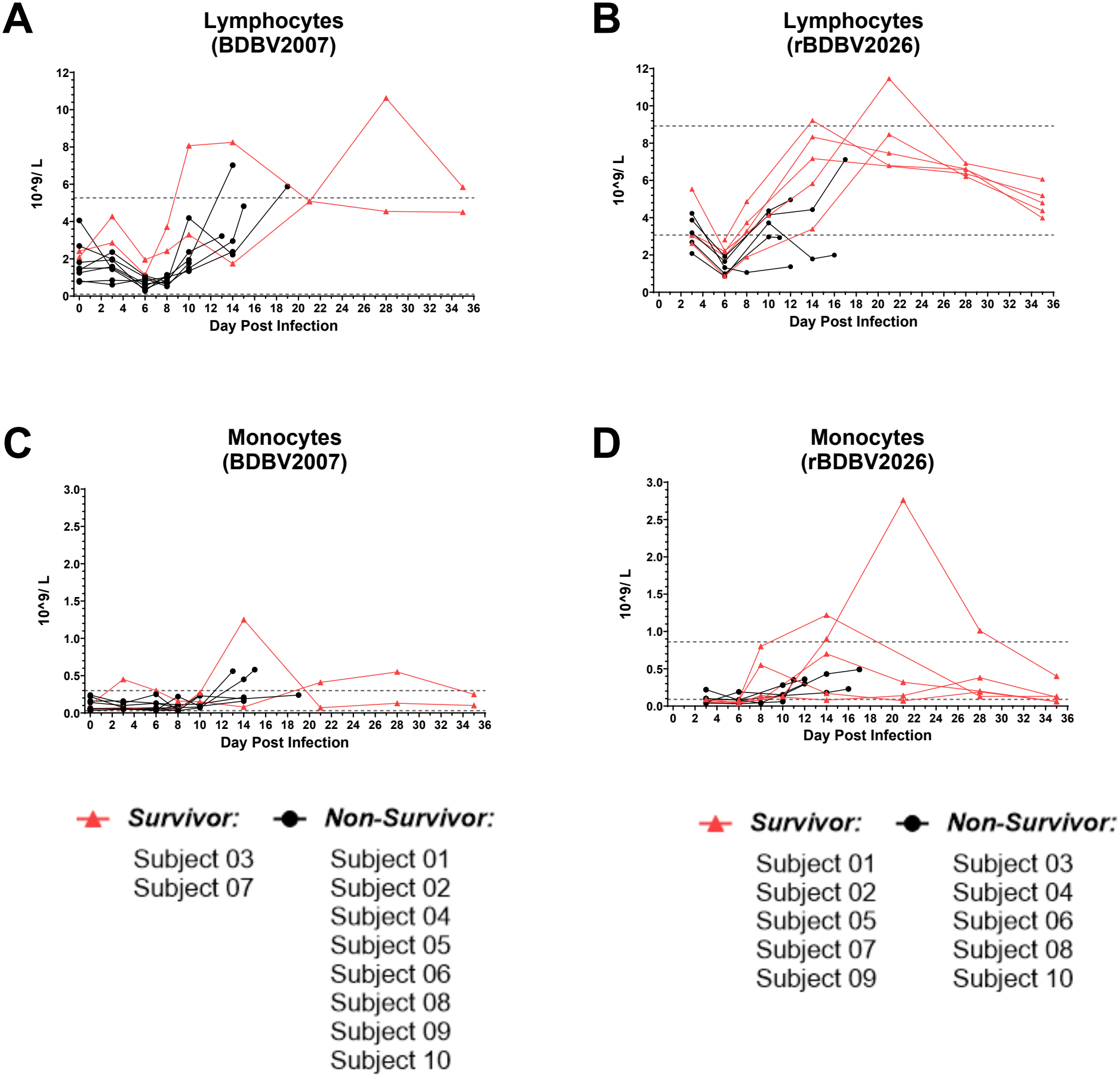
Comparison of immune related clinical pathology markers between the BDBV2007 stock (Figure A and C) and rBDBV2026 stock (Figure B and D). A and B – LYM (10^9/L), and C and D – MON (10^9/L). Black lines represent non-surviving subjects, and red lines for the surviving subjects. Grey dotted lines indicate the upper and lower baseline values for each analyte generated from the combined pre-challenge values for each cohort.

A similar peak in LYM (and minor peak in MON) was observed in BDBV2007 cohort Subject 07, with no corresponding viral peak.

Figure 6A and 6B compare the platelet (PLT) counts for all subjects. As expected, all subjects showed a decrease in PLTs during the expected critical phase with the two survivors in the BDBV2007 cohort then resolving to baseline. 3/5 surviving subjects (subjects 01, 05 and 09) in the rBDBV2026 cohort also showed a further decrease in PLT at end of study. However, this observation was not consistently reflected in activated partial thromboplastin time (aPTT) measurements (Figure 6E and 6F, with an increased clotting time observed only in rBDBV2026 cohort surviving subject 01 at 28 dpi.

**Figure 6:**
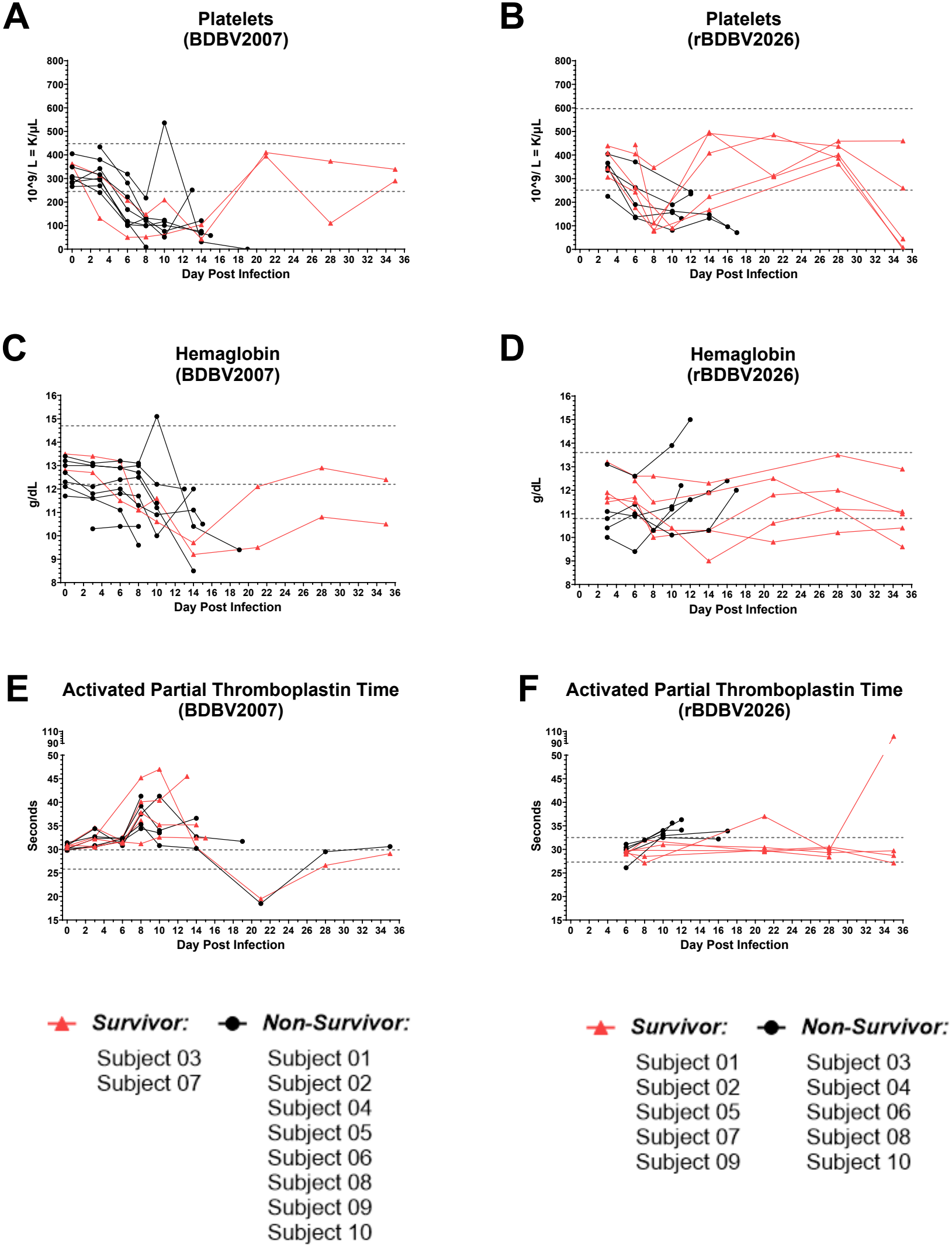
Comparative hematology and coagulation analysis between the BDBV2007 stock (A, C and E) and 2026 stock (B, D and F). A and B – platelets (PLT, 10^9/L = K/µL). C and D – hemaglobin (HGB, g/dL). E and F – activated partial thromboplastin time (aPTT, seconds). Black lines represent non-surviving subjects, and red lines for the surviving subjects. Grey dotted lines indicate the upper and lower baseline values for each analyte generated from the combined pre-challenge values for each cohort.

**Figure 7:**
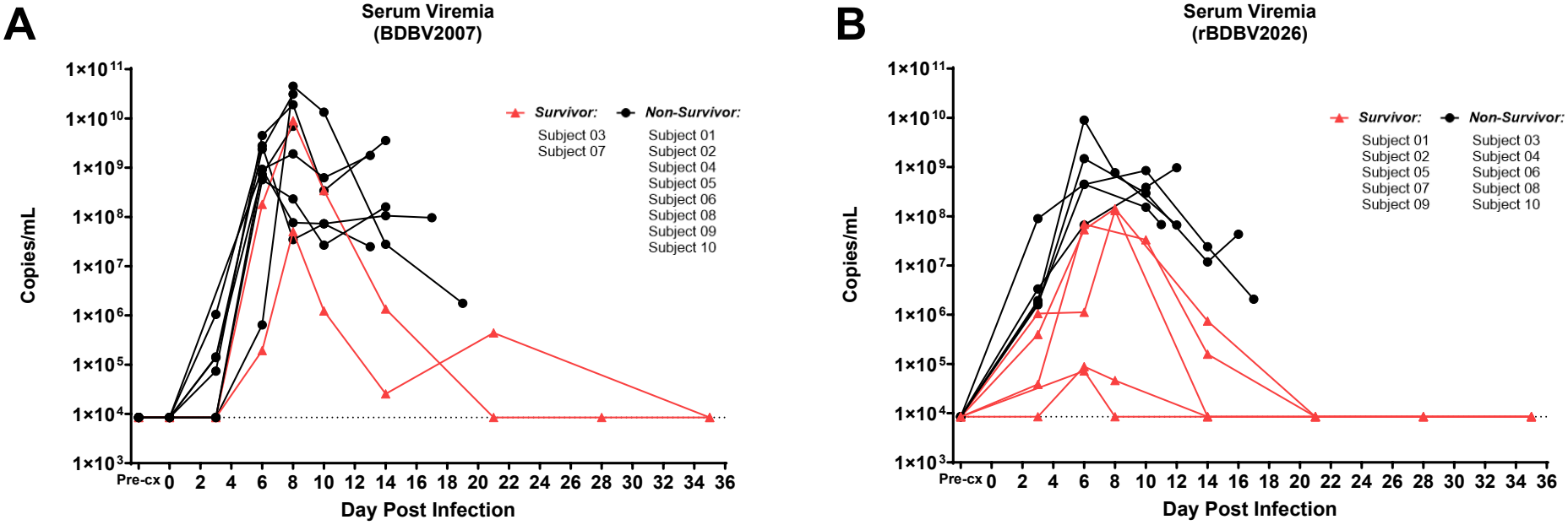
Comparative serum viremia as determined by RT-qPCR across study duration between the BDBV2007 stock (A) and rBDBV2026 stock (B). Black lines represent non-surviving subjects, and red lines for the surviving subjects. The lower limit of detection is displayed as the dotted line.

Additional hematological marker HGB (Figure 6C and 6D) coagulation marker aPTT (Figure 6E and 6F) remained stable for all subjects in the rBDBV2026 cohort with some minor increases in aPTT in non-surviving subjects (black lines, Figure 6F) just prior to death, with the exception of surviving subject 01 as described above. In contrast, the majority of animals in the BDBV2007 cohort demonstrated a pronounced increase in aPTT and decline in HGB during the critical phase, indicative of consumptive coagulopathy and consistent with EVD [25]. Notably, both survivors of this cohort had a drop in aPTT on 21 dpi before resolving to baseline.

All subjects exhibited detectable viremia with peak viral loads occurring between 6 and 14 dpi, consistent with previously reported NHP models of BDBV infection [23, 24]. The timing of peak viremia was broadly similar between the two challenge cohorts, and no statistically significant difference was observed in peak viral load during the critical phase. All surviving subjects in both cohorts (red lines) had undetectable viral loads by the end of the study at 35 dpi, consistent with clearance of detectable circulating virus.

### Gross Pathology

Gross lesions were more common and severe in the BDBV2007 cohort (8/10), compared to rBDBV2026 cohort (6/10), with gross findings occurring in all 13 non-surviving animals (Table 1) and rarely in surviving animals (Table 2 - 1/7). The following gross findings were only observed in the BDBV2007 cohort: hemorrhage and/or ulceration involving the skin (Supplementary Figure 3A), oral cavity (Supplementary Figure 3B), and nasal cavity (4/10); enlargement (5/10) and reddening (2/10) of the axillary LN draining the challenge site; liver hemorrhage (1/10) (Supplementary Figure 3C); jejunal intraluminal hemorrhage (1/10); and segmental testicular reddening (1/10). The most common gross lesions, which occurred in both cohorts, but were more frequent and/or severe in the BDBV2007 cohort, were: hepatic pallor or mottling (13/20), enlargement (10/20), accentuated lobular pattern (13/20), and friability (8/20) (Supplementary Figure 3C and G); splenic enlargement (4/20); duodenal mucosal reddening and/or intraluminal hemorrhage (6/20) (Supplementary Figure 3F); adrenal gland pallor (4/20), reddening (4/20), or friability (8/20); renal pallor (12/20) and softening (11/20) (Supplementary Figure 3D and G); and urinary bladder mucosal hemorrhage (9/20) (Supplementary Figure 3E). Only gastric body, gastric pylorus, and colonic lesions, consisting of reddening and/or intraluminal red mucoid material, occurred with greater frequency in the rBDBV2026 cohort (4/10, 1/10, and 2/10, respectively), compared to the BDBV2007 cohort (2/10, 0/10, and 1/10, respectively) (Supplementary Figure 3H). Gross pathology findings in both cohorts were largely consistent with the two previous reports of lesions in cynomolgus macaques infected with BDBV2007, administered at 1000 PFU IM, and are consistent with the constellation of lesions typical of Ebola virus disease (EVD) [21,23].

**Table 1:** Gross pathology of non-surviving cynomolgus macaques following challenge with either BDBV2007 or rBDBV2026 stocks:

|  |  | **BDBV 2007 (WT)** | **BDBV 2026 (Clone)** |
|---|---|---|---|
| **Total no. non-surviving animals** |  | **8/10** | **5/10** |
| **Body surface** | Cutaneous hemorrhage* | 4/8 (50%) | 0/5 (0%) |
|  | Gingival hemorrhage | 1/8 (12.5%) | 0/5 (0%) |
|  | Oral ulceration | 1/8 (12.5%) | 0/5 (0%) |
|  | Epistaxis (unilateral) | 2/8 (25%) | 0/5 (0%) |
| **LN, axillary (draining challenge site)** | Enlarged | 5/8 (62.5%) | 0/5 (0%) |
|  | Reddened | 2/8 (25%) | 0/5 (0%) |
| **Liver** | Pale / mottled tan to red | 8/8 (100%) | 5/5 (100%) |
|  | Enlarged | 7/8 (87.5%) | 3/5 (60%) |
|  | Accentuated lobular pattern | 8/8 (100%) | 5/5 (100%) |
|  | Friable | 7/8 (87.5%) | 1/5 (20%) |
|  | Hemorrhage | 1/8 (12.5%) | 0/5 (0%) |
| **Spleen** | Enlarged | 3/8 (37.5%) | 1/5 (20%) |
| **Stomach, body** | Mucosa reddened | 2/8 (25%) | 4/5 (80%) |
| **Stomach, pylorus** | Mucosa reddened | 0/8 (0%) | 1/5 (20%) |
| **Duodenum** | Mucosa reddened / intraluminal hemorrhage | 5/8 (62.5%) | 1/5 (20%) |
| **Jejunum** | Intraluminal hemorrhage | 1/8 (12.5%) | 0/5 (0%) |
| **Descending colon** | Mucosa/serosa reddened / red mucoid intraluminal material | 1/8 (12.5%) | 1/5 (20%)<sup>†</sup> |
| **Adrenal glands** | Pale | 2/8 (25%) | 2/5 (40%) |
|  | Reddened | 3/8 (37.5%) | 1/5 (20%) |
|  | Friable | 5/8 (62.5%) | 3/5 (60%) |
| **Kidneys** | Pale | 7/8 (87.5%) | 5/5 (100%) |
|  | Soft/friable | 7/8 (87.5%) | 4/5 (80%) |
| **Urinary bladder** | Mucosa reddened | 5/8 (62.5%) | 4/5 (80%) |
| **Testis (left)** | Segmentally reddened | 1/8 (12.5%) | 0/5 (0%) |

\*Cutaneous hemorrhage varied from minimal to moderate petechiae (periorbital, mandibular, shoulders, axillae, biceps, medial forearms, ventral thorax, inguinal region, medial thighs, medial distal hindlimbs), to large, patchy areas of hemorrhage (distal forelimbs, distal hindlimbs, inguinal region, tail).
<sup>†</sup> Not shown in table is the gross pathology finding of dark red mucoid material in the descending colon of subject ID 02, BDBV 2026 (Clone), as this was a surviving animal. This was the only gross pathology finding in any surviving animal with either BDBV 2007 (WT) or BDBV 2026 (clone).

**Table 2:** Gross pathology of surviving cynomolgus macaques following challenge with either BDBV2007 or rBDBV2026 stocks:

|  |  | **BDBV 2007 (WT)** | **BDBV 2026 (Clone)** |
|---|---|---|---|
| **Total no. animals** |  | **10** | **10** |
| **Body surface** | Cutaneous hemorrhage* | 40% | 0% |
|  | Gingival hemorrhage | 10% | 0% |
|  | Oral ulceration | 10% | 0% |
|  | Epistaxis (unilateral) | 20% | 0% |
| **LN, axillary (draining challenge site)** | Enlarged | 50% | 0% |
|  | Reddened | 20% | 0% |
| **Liver** | Pale / mottled tan to red | 80% | 50% |
|  | Enlarged | 70% | 30% |
|  | Accentuated lobular pattern | 80% | 50% |
|  | Friable | 70% | 10% |
|  | Hemorrhage | 10% | 0% |
| **Spleen** | Enlarged | 30% | 10% |
| **Stomach, body** | Mucosa reddened | 20% | 40% |
| **Stomach, pylorus** | Mucosa reddened | 0% | 10% |
| **Duodenum** | Mucosa reddened / intraluminal hemorrhage | 50% | 10% |
| **Jejunum** | Intraluminal hemorrhage | 10% | 0% |
| **Descending colon** | Mucosa/serosa reddened / red mucoid intraluminal material | 10% | 20% |
| **Adrenal glands** | Pale | 20% | 20% |
|  | Reddened | 30% | 10% |
|  | Friable | 50% | 30% |
| **Kidneys** | Pale | 70% | 50% |
|  | Soft/friable | 70% | 40% |
| **Urinary bladder** | Mucosa reddened | 50% | 40% |
| **Testis (left)** | Segmentally reddened | 10% | 0% |

\*Cutaneous hemorrhage varied from minimal to moderate petechiae (periorbital, mandibular, shoulders, axillae, biceps, medial forearms, ventral thorax, inguinal region, medial thighs, medial distal hindlimbs), to large, patchy areas of hemorrhage (distal forelimbs, distal hindlimbs, inguinal region, tail).

## Discussion

Well-characterized NHP models of BDBV infection are essential to establish the efficacy of candidate vaccines and antibody therapeutics and to provide the translational foundation necessary for regulatory approval. The continued emergence of BDBV outbreaks reinforces the urgency of advancing such countermeasures to ensure rapid, evidence-based response capabilities and to mitigate morbidity and mortality associated with this high-consequence pathogen.

Here we describe comparative model development of the BEI sourced 2007 stock and a molecular clone of the early circulating consensus sequence of the 2026 outbreak and the potential suitability of a new reverse-genetics derived challenge stock. Prior investigations which focused on the characterization of disease in NHP or ferrets following challenge with a single historical BDBV isolate [22,23,24] resulted in similar observations to our 2007 cohort with respect to circulating viremia (as detected by RT-qPCR), clinical pathology markers and gross pathology outcome. However, our study has extended this analysis by evaluating the impact of outbreak-related viral genetic variation on disease expression through direct comparison of a historical challenge stock and a recombinant clone representing the contemporary 2026 outbreak lineage. We observed differences in mortality between viral stocks (80% vs 50%) which may impact the statistical design of future efficacy studies, however this observation will need to be confirmed with the addition of more control data from further BDBV challenge studies. In addition, we observed a delayed presentation of clinical symptoms and differences in the clinical pathology and comparative pathology wherein the r2026BDBV cohort displayed reduced organ hemorrhage severity. It is important to note that the absence of a significant difference in peak viremia between cohorts, despite differences in survival and clinical pathology outcomes, suggests that peak circulating virus alone may not account for the differences in disease outcomes observed between the two BDBV variants. Rather, the differences in disease severity may reflect additional factors, including the kinetics of viral clearance, tissue viral burden, and host inflammatory and immune responses. These factors may also be influenced by the composition of each stock wherein the 2007 challenge material contains a more mixed population in comparison to the rBDBV2026 stock, though both stocks have a similar 7U/8U ratio.

The age of the animals in each cohort is a further contributing factor which may have impacted the outcomes. The mean ages and weights of the 2007 and r2026 cohorts were 7.4 and 2.9 years, and 6.24 and 2.51 Kg, respectively. While age impacts disease outcomes in other virus models [33,34], the impact on filovirus models has not been reported and so additional work will be needed to evaluate the effect within this model. The origin of the animals in each cohort (Vietnam and Cambodia, see supplementary table 1) is an additional variable. Previous literature [35] has described the differences between macaque populations in relation to clinical pathology [36], pathology findings [37] and Ebola disease kinetics [38]. As additional NHP BDBV studies are performed, control group data can be utilized to more accurately understand the impact of age and NHP origin on disease outcomes.

Using a recombinant virus is a non-traditional approach to NHP model development. However, as a well characterized challenge stock derived from a clinical isolate remains unavailable and the ongoing outbreak necessitates a rapid response, a sequence-matched recombinant virus represents a meaningful surrogate. Furthermore, this approach can provide a useful alternative for efficacy model development in future outbreaks where the phenotype of historical variants are dissimilar and clinical isolates are not accessible. Challenge stock suitability is an ongoing discussion in the field of efficacy testing. Whilst a recombinant challenge stock does not reflect a circulating pool competing viral variants, it does provide a genetically defined challenge agent which may improve reproducibility across future studies. Nevertheless, further model verification is required, and future work aims to compare rBDBV2026 to a well-characterized clinical isolate stock derived from the current outbreak. This work will help better evaluate the potential for using reverse genetics to create well characterized stock material under the FDA’s “Animal Rule” when a clinical isolate from the field is unavailable.

These data provide the first characterization of the rBDBV2026 model using cynomolgus macaques in the context of the previously published 2007 stock and will help inform the design of future efficacy studies and the differences in pathogenesis between historical viral variants.

## Methods

### Ethics Statement

All work with NHPs was approved by Boston University IACUC and overseen by an attending veterinarian. Recombinant work was approved by the Boston University Institutional Biosafety Committee. Work with BDBV was performed in an A/BSL4 laboratory at the National Emerging Infectious Diseases Laboratories, Boston University.

### Recombinant BDBV rescue

The BDBV 2026 genome (PP_006XHKB.1) was synthesized as six gene fragments through Twist Bioscience. Fragments were assembled into a CMV promoter-driven full-length clone using NEB HiFi assembly master mix and propagated in NEB Stable *E. coli*. Virus was rescued by transfecting 1 ug of full-length clone and support plasmids (125 ng pCAGGS-EBOV NP, 125 ng pCAGGS-EBOV VP35, 75 ng pCAGGS-EBOV VP30 and 1 ug pCAGGS-EBOV L) into 293T cells using TransIT LT1. 24 hours post transfection, 293Ts were transferred to a T25 flask containing 5e5 Vero E6 cells. Supernatant was collected and clarified 11 days post transfection. Recombinant BDBV 2007 (Genbank NC_014373.1) was constructed and rescued in the same manner.

### BDBV growth curve

1e6 Huh7 cells were seeded in T25 flasks and infected at MOI 0.01 with rBDBV 2007/2026. Supernatant was collected daily until day 6 post infection. Samples were titered on Huh7 cells by focus-forming assay using a BDBV GP polyclonal antibody (IBT 0304-001).

### 2026 growth and characterization

Virus was amplified from the recovered seed stock in T225 flasks of VeroE6 cells infected with a blind MOI dilution of 1/1000 in DMEM + 2% HI-FBS. Infected cells were observed daily for progression of cytopathic effect (CPE). Stock supernatant was harvested and clarified by centrifugation at 5,250 RCF at 4°C for 10 min and heat inactivated FBS concentration (GIBCO) was increased to a final concentration of 10% prior to cryopreservation at −80°C. Stocks were characterized to include negative sterility testing using tryptic soy broth and thioglycolate medium with dextrose (negative for growth out to 14 days) and analysis for mycoplasma species (none detected) using the MycoStrip detection system (InvivoGen). Endotoxin levels were determined using the Lonza QCL-1000 endpoint chromogenic LAL assay (<1 EU/mL).

### Sequencing

The rBDBV2026 molecular clone was sequenced to over 4500x depth using tiled amplicon sequencing, then additionally sequenced with a non-targeted sequencing approach to cover gaps between amplicons (Supplemental Figure 1). Nanopore data were basecalled with dorado (sup v5.2.0), filtered to Q10, and aligned with minimap2 (map-ont). Consensus sequence (minimum frequency 0.5) and variants (minimum frequency 0.02) were called with samtools and iVar (minimum depth 100). This showed agreement with the expected genome sequence, with no consensus-level mutations other than the Y base in the reference sequence at nucleotide 18879 being T. Three single-nucleotide variants were present above 2% frequency (T to C at nucleotide 3046 with 3.8% frequency, G to A at nucleotide 10727 with 3.8% frequency, and A to G at nucleotide 13962 with 6.6% frequency). The untargeted sequencing also showed no evidence of contamination or adventitious agents in the stock. The full consensus sequence and raw reads were deposited in Pathoplexus under accession PP_007JXB5.2. Published sequencing data (BioProject PRJNA242964) for the 2007 BEI BDBV stock were analyzed for comparison. Briefly, all paired-end Illumina .FASTQ files from BDBV samples in the project were merged using BBMap (v38.16). Quality and adapter trimming were done with fastp (vx). Reads were aligned to the reference genome (NC_014373.1) using bwa-mem (v0.7.19.) Consensus sequence (minumum frequency 0.5) and variants (minimum frequency 0.02) were called with samtools (v1.18) and iVAR (v2.1.3.1, minimum depth 100).

### DI-tector Analysis

To quantify potential defective viral genomes (DVGs), FASTQ files were analyzed using DI-tector [32] with the minimum segment set to 15 and a minimum read count of two. Briefly, reads that did not align perfectly to the BDBV genome (PP_006XHKB.2 or NC_014373.1, based on cohort) were isolated and realigned to the viral reference genome. Of these, reads that aligned to two distinct parts of the viral genome, indicating a breakpoint and reinitiation site, were classified as 5’copy-back (cb), 3’cb, or deletion DVGs. Deletion DVG reads were filtered for those with at least a 100 nt removal. The numbers of DVG junction-containing reads were normalized against the total number of viral reads in each FASTQ file.

### Virus challenge with BDBV in NHP

Each NHP was challenged with 0.5 mL administered intramuscularly in the right deltoid with a target inoculum concentration of 1.00E+04 PFU. Challenge dilutions were prepared in DPBS (Gibco). Based on the reported incomplete lethality in cynomolgus macaques following a 1.00E+03 PFU BDBV challenge in the literature, a 1.00E+04 PFU IM dose was selected to increase lethality potential in control animals. The well-characterized BEI challenge stock was selected for the BDBV2007 cohort to minimize challenge-agent variability and support robust efficacy interpretation across laboratories and medical countermeasure products, particularly in the context of product approval. Actual challenge back titers were determined using a crystal violet plaque assay (described below) and were: BDBV2007 - 1.03E+04 PFU delivered (measured from a pre-challenge aliquot) and 1.11E+04 PFU delivered (measured from a post-challenge aliquot); rBDBV2026 - 7.67E+03 PFU delivered (pre-challenge aliquot) and 8.58E+03 PFU delivered (post-challenge aliquot).

### Clinical pathology

Complete blood counts were performed on ethylenediaminetetraacetic acid-anticoagulated (EDTA) whole blood using the Abaxis VetScan HM5 (Zoetis, Parsippany, NJ, USA). Clinical chemistry analysis was performed on sera using the Abaxis Piccolo Biochemistry Panel Plus rotor with the Piccolo Xpress Analyzer (Zoetis, Parsippany, NJ, USA). Commercially available controls from Zoetis, (Parsippany, NJ, USA) were used on the day of analysis to confirm proper functionality of both hematology and clinical chemistry instruments prior to testing study samples. Coagulation was performed using the GlinX InCoag (Zoetis, Parsippany, NJ, USA) using whole blood collected in a 3.2-3.8% sodium citrate tube.

### Quantification of viral titer via plaque assay

Samples were diluted in DMEM (Gibco) supplemented with 1X GlutaMAX, 1 mM sodium pyruvate, 10% FBS (Gibco) and 1X non-essential amino acids (Gibco) before 200 µL was added to the confluent monolayers of NR-596 Vero E6 cells (ATCC) and incubated in a 5% CO2 incubator at 37 °C for 1 hour. Cells were then overlaid with a 1:1 solution of 2.5% (v/v) Avicel® RC-591 microcrystalline cellulose and carboxymethylcellulose sodium (DuPont Nutrition & Biosciences) and 2x Modified Eagle Medium (Thermo Fisher) supplemented with 100X antibiotic-antimycotic (Themo Fisher) and 100X GlutaMAX both to a final concentration of 2X, and 10% (v/v) FBS. Plates were then incubated before the monolayers were fixed using 10% (v/v) neutral buffered formalin (NBF) (Fisher Sci) for at least 6 hours and stained with 0.2% (v/v) aqueous Gentian Violet (Fisher Sci) in 10% NBF for 30 minutes, followed by rinsing and plaque counting.

### Quantification of viremia via RT-qPCR

Primer and probe sequences have been previously described [26] and were obtained from IDT. RT-qPCR reactions were set up using Superscript III Platinum One-Step qRT-PCR kit (Invitrogen) and run for 45 cycles with a 60°C annealing temperature.

## Acknowledgements

This work was supported by funding through CEPI and through NIH grant UC7AI095321. We thank the support of the Boston University Animal Research Services who enabled this work. The following reagent was obtained through BEI Resources, NIAID, NIH: Bundibugyo virus isolate Bundibugyo virus/H.sapiens-tc/UGA/2007/Butalya-811250, NR-48869. Thank you to Jillian Grassia for helping create Figure 2.

