## Supplemental Material for "Comparison of Disease Following Infection with Historical (2007) and Contemporary (2026) Bundibugyo Virus Variants in Nonhuman Primates"

Supplemental Table 1:

The following table describes the demographics of each cohort:

| Cohort | Subject | Age (year) | Weight (Kg) | Sex | Origin |
| --- | --- | --- | --- | --- | --- |
| BDBV2007 | 01 | 8 | 4.71 | F | Asian (Cambodia) |
| BDBV2007 | 02 | 7 | 5.01 | F | Asian (Cambodia) |
| BDBV2007 | 03 | 7 | 5.29 | F | Asian (Cambodia) |
| BDBV2007 | 04 | 7 | 6.35 | F | Asian (Cambodia) |
| BDBV2007 | 05 | 7 | 8.21 | M | Asian (Cambodia) |
| BDBV2007 | 06 | 8 | 8.19 | M | Asian (Cambodia) |
| BDBV2007 | 07 | 7 | 7.83 | M | Asian (Cambodia) |
| BDBV2007 | 08 | 7 | 6.92 | M | Asian (Cambodia) |
| BDBV2007 | 09 | 8 | 5.38 | F | Asian (Cambodia) |
| BDBV2007 | 10 | 8 | 4.52 | F | Asian (Cambodia) |
| rBDBV2026 | 01 | 2 | 1.77 | F | Asian (Vietnam) |
| rBDBV2026 | 02 | 2 | 2.36 | F | Asian (Vietnam) |
| rBDBV2026 | 03 | 3 | 2.43 | F | Asian (Vietnam) |
| rBDBV2026 | 04 | 4 | 2.50 | F | Asian (Vietnam) |
| rBDBV2026 | 05 | 3 | 2.55 | F | Asian (Vietnam) |
| rBDBV2026 | 06 | 3 | 2.75 | M | Asian (Vietnam) |
| rBDBV2026 | 07 | 3 | 2.64 | M | Asian (Vietnam) |
| rBDBV2026 | 08 | 3 | 2.62 | M | Asian (Vietnam) |
| rBDBV2026 | 09 | 3 | 2.70 | M | Asian (Vietnam) |
| rBDBV2026 | 10 | 3 | 2.73 | M | Asian (Vietnam) |

Note, animals used in each cohort were sourced from Inotiv (BDBV2007 cohort) and Worldwide Primates (rBDBV2026 cohort).

Supplemental Table 2:

The following table describes the euthanasia criteria used in both studies:

| Euthanasia Score | Description |
| --- | --- |
| 0 | Alert, responsive, normal activity, free of disease signs or exhibits only resolved/resolving disease signs |
| 1 | Slightly diminished general activity, subdued but responds normally to external stimuli |
| 2 | Withdrawn, may have head down, or fetal posture, or hunched, or reduced response to external stimuli |
| 3 | Recumbent but able to rise if stimulated, or moderate to dramatically reduced response to external stimuli |
| 4 | Persistently recumbent, or severely or completely unresponsive, or may have signs of respiratory distress |

### Supplemental Figure 1:

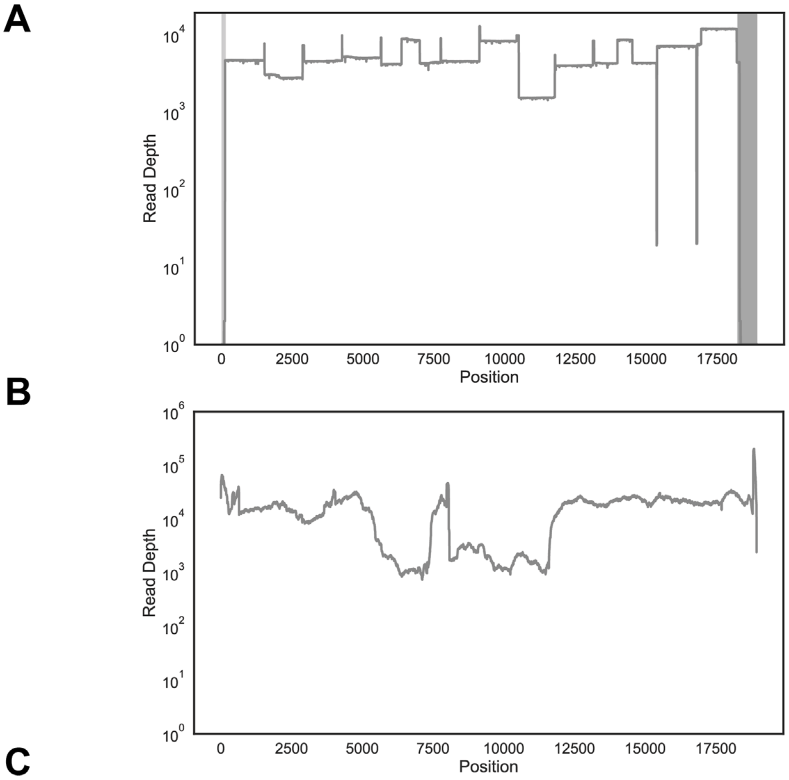



**C**

| Viral protein | Nucleotide | Amino acid | Frequency (2007) | Frequency (2026) |
| --- | --- | --- | --- | --- |
| Noncoding | G247T | – | 3.1% | – |
| | G247A | – | 4.3% | – |
| NP | A572G | R39G | 3.2% | – |
| | T691C | C78C | 3.4% | – |
| | C1223+A | T258N | 4.3% | – |
| | G1907A | V484I | 5.3% | – |
| | G1964+A | N505K | 4.5% | – |
| Noncoding | A2767G | – | 4.8% | – |
| | T3046C | – | – | 3.8% |
| VP35 | C3989T | P294P | 6.1% | – |
| GP | T6899+A | 7U-8U insertion | 3.6% | 5.1% |
| | A7021G | Q39Q | 3.9% | – |
| | A7021G | K334R | 3.9% | – |
| | C7118T | P72S | 7.0% | – |
| | C7118T | P366P | 7.0% | – |
| VP24 | G10727A | M136I | – | 3.8% |
| | A10891G | H186R | 7.0% | – |
| | C11027+A | P234T | 3.0% | – |
| L | A11578T | Q4H | 13.8% | – |
| | G11952A | G129E | 7.1% | – |
| | G11952+AA | N131K | 3.9% | – |
| | G11952+A | N131K | 5.4% | – |
| | C13247A | R561R | 5.6% | – |
| | A13962G | K804R | – | 6.6% |
| | T15601C | H1345H | 9.5% | – |
| | A16016C | K1484Q | 3.1% | – |
| | T17697-N | V2045C | 22.2% | – |
| | G17701+T | Q2046S | 22.8% | – |
| | T17705-N | Y2047L | 23.1% | – |
| Noncoding | G18802A | – | 14.7% | – |
| | Y18879T | – | – | 100.0% |
| | C18898+A | – | 74.8% | – |
| | A18940C | – | 8.8% | – |

*Supplemental Figure 1: Sequencing of rBDBV2026 molecular clone stock. (A) Depth of coverage across the rBDBV2026 genome from tiled amplicon-based sequencing. Grey bars represent genomic regions that were examined with non-targeted sequencing to supplement low coverage. (B) Depth of coverage across the genome from Illumina RNA-sequencing of BDBV2007 stock. (C) Single nucleotide variants above 2% frequency in both stocks.*

### Supplemental Figure 2:

**A**

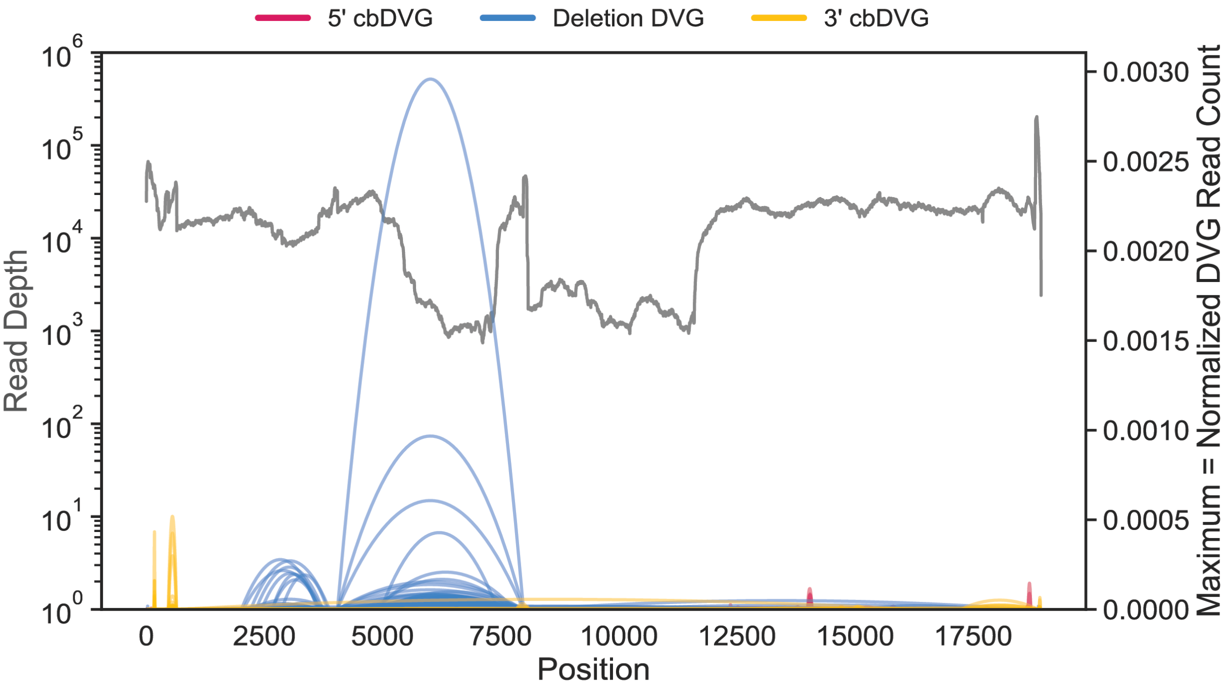


*Supplemental Figure 2: DI-tector analysis of BDBV2007 stock. Gray line indicates read depth (left Y axis). DVGs are visualized by their breakpoint and reinitiation site junctions along the X axis. Height of each arc (right Y axis) indicates the number of reads mapping to the specific junction site combination.*

### Supplemental Figure 3:

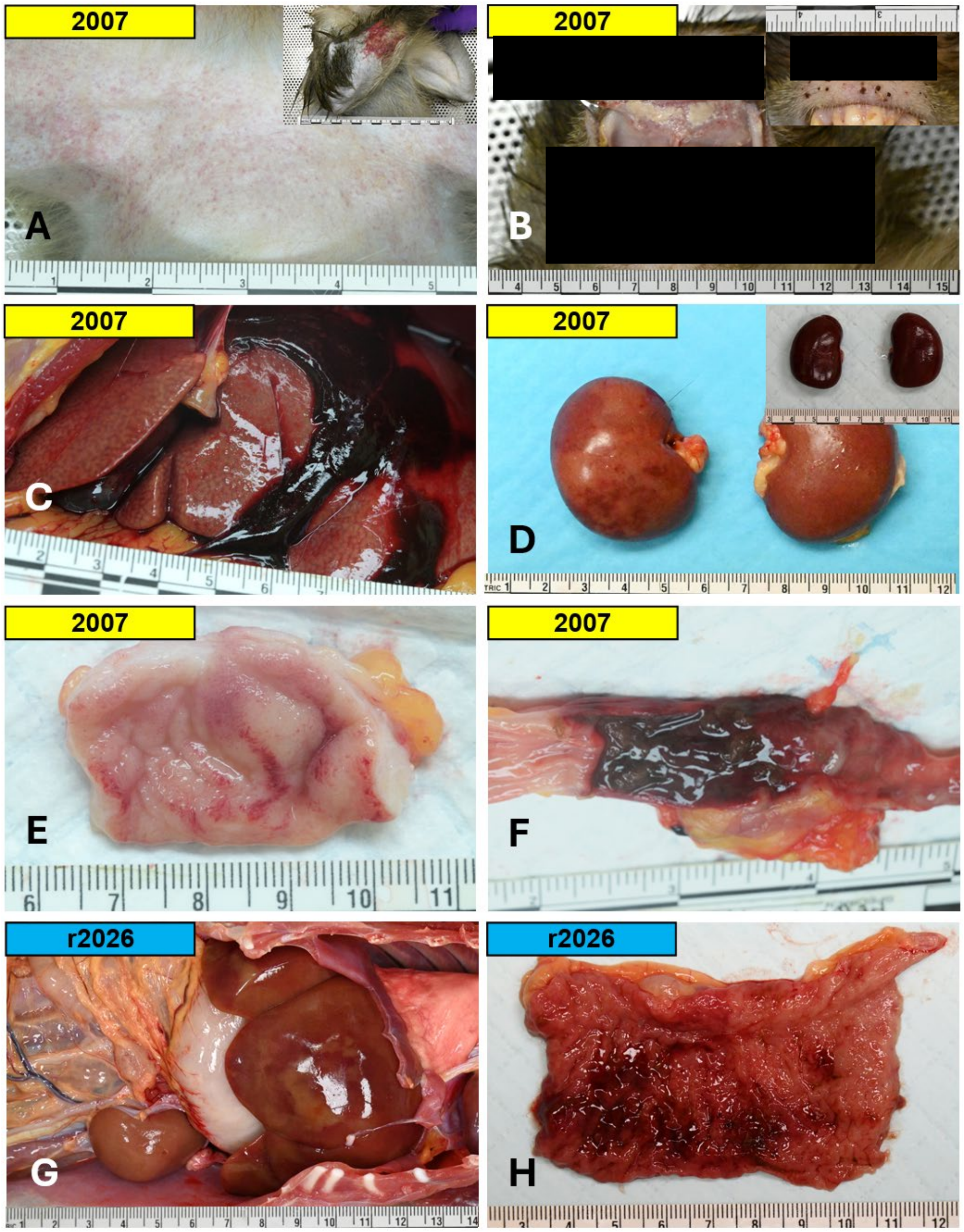



*Supplementary Figure 3: Bundibugyo virus BDBV2007 wild type variant, Cynomolgus macaques, preterminal deaths unless otherwise specified. A - Subject 09. Inguinal region, moderate petechiation. Inset: Subject 06. Distal forearm, patchy cutaneous hemorrhage. B - Subject 06. Upper lip, mucosal ulceration. Inset: Subject 06. Skin crusting. C - Subject 08. Liver, mildly enlarged, markedly pale, accentuated lobular pattern, friable, and partially covered by hemorrhage. D - Subject 06. Kidneys, soft and pale with red mottling. Inset: Subject 03 (terminal sacrifice). Kidneys, normal. E - Subject 08. Urinary bladder, moderate multifocal mucosal reddening. F - Subject 09. Duodenum, segmental transmural reddening with intraluminal hemorrhage. G-H: Bundibugyo virus 2026 clone variant, Cynomolgus macaques. G - Subject 08. Liver, minimally enlarged, moderately pale, and enhanced lobular pattern; left kidney, pale. H - Subject 02. Descending colon, dark red mucoid material lining the mucosal surface.*
